# Transgene-free immortalisation of bovine satellite cells by genetic disruption of CDKN2A

**DOI:** 10.64898/2026.11.25.768841

**Authors:** S. Shirley, L. Schaeken, B. Martins, A. Bister, S. Spaans, I. Guerra, R. Hueber, R. G. J. Dohmen, L. Melzener, C. Börlin, J. Pimenta, A. Doğan, J.E. Flack, M. J. Post, D. Raina

## Abstract

Production of cultivated meat demands a supply of cells that differentiate into muscle, even after extended proliferation. As primary bovine satellite cells (^Prim^SCs) lose proliferation and differentiation capacity over prolonged culture, immortalised cell lines are necessary for rapid commercialisation. Here, we report the first evidence of a transgene-free single knockout mRNA-hit-and-run-based strategy that yields immortalised bovine satellite cells (^Imm^SCs). We demonstrate targeted disruption of CDKN2A alone is sufficient to immortalise SCs from three cow breeds. ^Imm^SCs maintained a 17h doubling time over 75 population doublings, while sustaining myogenic potential in 2D and 3D differentiation. Transcriptionally, ^Imm^SCs evade senescence and continue to resemble young primary cells. Finally, we show that ^Imm^SCs are non-tumorigenic and proliferate even with a 90% reduction in FGF-2, HGF, and T_3_. By combining immortalisation with regulatory compatibility, we demonstrate a simple and generalisable single-locus disruption strategy that minimizes batch variability and enables scalable production of cultivated meat.

## Introduction

Cultivated meat is a sustainable, animal-free paradigm for global protein production, yet its commercial realization is fundamentally constrained by the lack of widely available livestock cell lines. While primary satellite cells from bovine skeletal muscle (bSCs) appear as an ideal source due to their innate capacity to proliferate and differentiate into mature myofibres (1,2), they are severely restricted by a finite proliferative lifespan. Serial subculturing rapidly triggers replicative senescence, causing growth arrest, altered cellular morphology, and rapid and irreversible loss of myogenic potential (3,4). These changes limit the total biomass that can be generated from an individual source of cells, necessitating recurrent isolations which introduces significant variability and limits bioprocess reproducibility.

The generation of immortalised cell lines can provide an unlimited source of cells with consistent proliferation and differentiation characteristics. Immortalisation requires stable circumvention of molecular mechanisms that impose replicative senescence, such as telomere attrition, oxidative damage, and mitochondrial dysfunction, that converge on canonical cell cycle arrest pathways (5,6). Previous work has demonstrated that bSCs can be immortalized through constitutive expression of bovine telomerase reverse transcriptase (TERT) and cyclin-dependent kinase 4 (CDK4), suggesting that telomere shortening could be partially responsible for bSC senescence (7).

However, transgene-dependent approaches carry significant limitations. Non-targeted integration methods lack control over copy number and insertion site, potentially resulting in insertional mutagenesis and epigenetic silencing of expression cassettes during prolonged culture (8). The presence of stably integrated regulatory elements and selectable markers derived from non-bovine proteins further increases the complexity of molecular and safety characterization of cell lines developed for the purpose of food. Targeted modification of endogenous loci, without stable incorporation of foreign DNA or gene editing tools, is therefore a highly desirable alternative from a biological, safety and a regulatory standpoint.

The CDKN2A locus represents a promising endogenous target for this purpose. Through alternative splicing, CDKN2A encodes p16INK4a, which enforces G1 arrest via the Retinoblastoma (Rb) pathway, and p14ARF, which stabilizes p53 in response to cellular stress (9–12). We hypothesized that disruption of this gene could permit sustained proliferation in the absence of constitutive transgene expression. Using a transient mRNA-based CRISPR/Cas9 double-nickase approach we disrupt this locus in primary bSCs derived from three genetically distinct donor animals and show that this transgene-free strategy reproducibly generates functionally immortalised bSC cell lines. We characterize its effects on long-term proliferation, senescence, transformation and myogenic differentiation in 2D and 3D cultures. Our strategy provides a reliable method for generating gene-edited immortalized bSC lines, minimizing batch variability and enabling scalable cell production for cultivated meat.

## Results

### CDKN2A disruption immortalises bovine satellite cells

The bovine CDKN2A locus (8:22,085,420-22,121,720) yields two cell cycle proteins, p14ARF and p16INK4a, with an overlapping exon (Fig 1A). We targeted this exon for disruption to achieve simultaneous inactivation of both genes by nucleofection of nickase (SpCas9-D10A) mRNA and paired sgRNAs. To assess how this immortalisation strategy generalised across different breeds of cattle, we applied it to three biologically independent primary bovine satellite cell isolations, ^Prim^SC-161, ^Prim^SC-174, ^Prim^SC-337, from different breeds of cattle (Fig 1B). Our approach resulted in an indel frequency >90% for all cell lines (Supp Figs 1A, B) (13).

**Figure 1:**
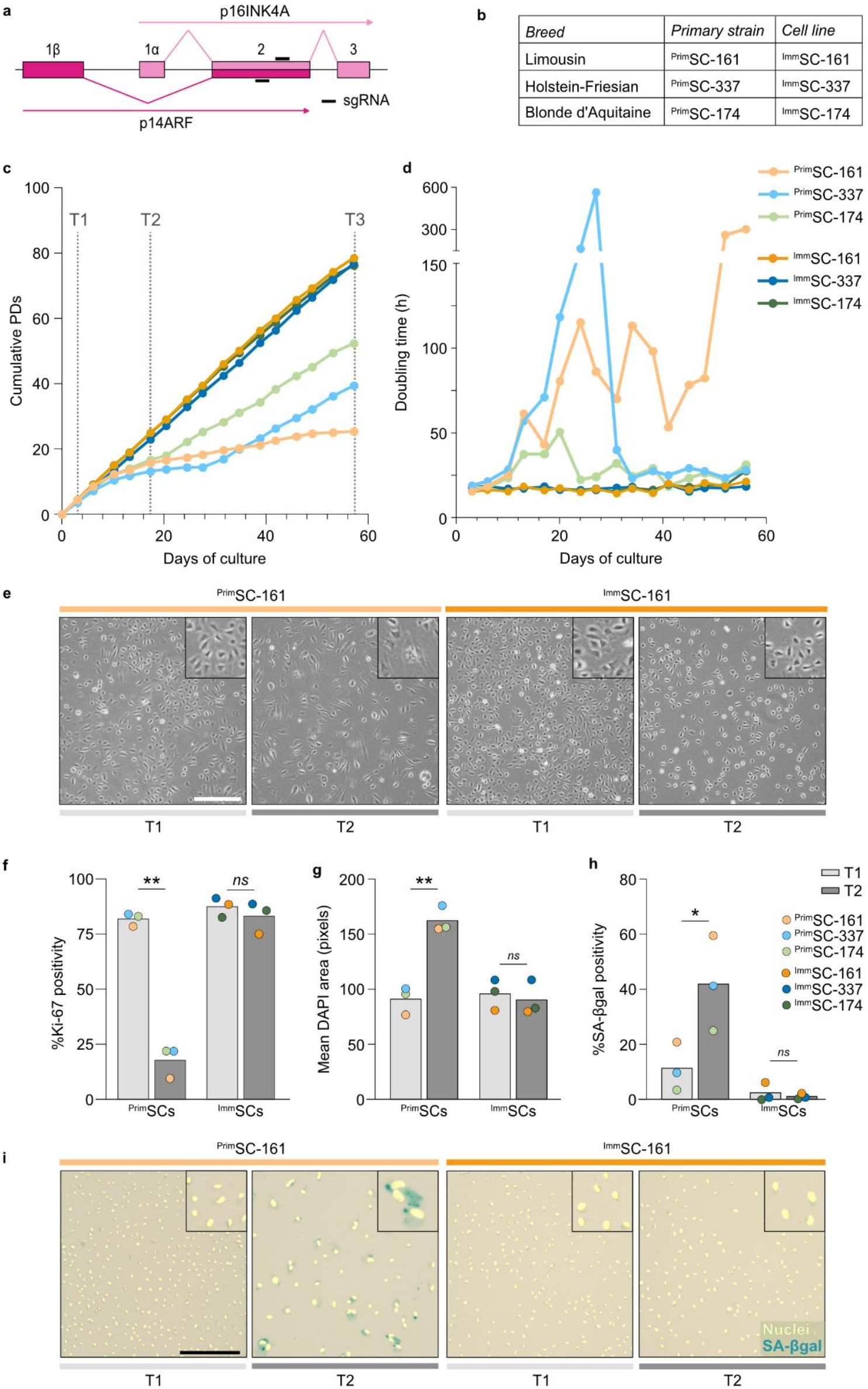
^Imm^SCs evade early entry into senescence. (a) Depiction of the bovine CDKN2A locus. p14ARF is encoded by exons 1**β** and 2, while p16INK4A is encoded by exons 1ɑ, 2 and 3. Two sgRNAs (black bars) were designed to target exon 2 and simultaneously disrupt expression of both proteins. (b) Summary of primary donor strains (^Prim^SCs) and their matched immortalized counterparts (^Imm^SCs) including donor breeds. (c) Growth curves of ^Prim^SCs and ^Imm^SCs cultures during long term proliferation assay. Points on curves indicate a passage. T1 (3 days), T2 (17 days), and T3 (57 days) indicate timepoints referenced in the text, PDs = population doublings. (d) Doubling time (hours) of ^Prim^SCs and ^Imm^SCs cultures during long term proliferation assay. Points on curves indicate a passage. (e) Phase contrast images of ^Prim^SC-161 and ^Imm^SC-161 at T1 and T2. Scale bar, 500 µm. (f) Flow cytometric analysis of Ki-67 expression in ^Prim^SCs and ^Imm^SCs at T1 and T2. (g) Mean nuclear area of ^Prim^SCs and ^Imm^SCs quantified via DAPI staining. For each condition n>100 cells were analysed. (h) Quantification of SA-β-galactosidase (SA-β-gal) activity from images shown in (I), expressed as the percentage of positive cells. For each condition n>200 cells were analysed. (i) Representative brightfield images of SA-β-gal staining of ^Prim^SC-161 and ^Imm^SC-161 at T1 and T2. The presence of blue precipitate identifies senescent cells. Nuclear masks are pseudocoloured yellow for visibility. Scale bar, 300 µm.

We compared the replicative capacity of ^Prim^SCs to their matched ^Imm^SC counterparts through a long-term 2D proliferation experiment. Over a 57-day culture period, ^Imm^SCs averaged 77.2 ± 1.2 population doublings (PDs), compared to the ^Prim^SCs average of 39.1 ± 13.5 PDs (Fig 1C). Consistent with this, all ^Imm^SCs had significantly shorter and more consistent doubling times (DT_avg_ = 17.4 ± 0.3 hours), compared to ^Prim^SCs (DT_avg_ = 66.8 ± 35.0 hours) (Fig 1D, Supp Fig 1C). The sustained growth of ^Imm^SCs was reflected in their morphology: even after extended culture, ^Imm^SCs retained the compact and rounded phenotype characteristic of young ^Prim^SCs at timepoint 1 (T1, day 3 of culture) (Fig 1E, Supp Fig 1D). In contrast, ^Prim^SCs rapidly changed morphology, becoming markedly stretched by timepoint 2 (T2, day 17 of culture) (Fig 1E, Supp Fig 1D), hence we termed this the senescence crisis point. Interestingly, while ^Prim^SC-161 failed to re-enter the cell cycle after T2, ^Prim^SC-174 and ^Prim^SC-337 eventually regained their proliferative behaviour, suggestive of a spontaneous immortalisation event (14). Notably however, the post-crisis growth rates of these ^Prim^SCs, measured over the interval from day 27 to day 57, continued to lag behind the sustained and consistent growth of their matched ^Imm^SCs (^Imm^SC DT_avg_(T_D27_-T_D57_) = 18.1 ± 0.8 hours; ^Prim^SC-174/337 DT_avg_(T_D27_-T_D57_) = 27.0 ± 1.5 hours, Fig 1D, Supp Fig 1C).

To study the emergence of senescence markers, we focused on comparisons between T1 and T2. While ^Imm^SCs continued to enter the cell cycle at the same rate, inferred from the level of Ki-67 positivity, ^Prim^SCs experienced a significant reduction between T1 and T2 (Fig 1F, Supp Fig 1E), mirroring the decline in proliferation evident from the growth curves. Consistent with these molecular shifts, we observed morphological remodelling in primary cells, while immortalised cells continued to retain the same characteristics as at T1. ^Prim^SCs increased their nuclear area by 1.78-fold at T2 (Fig 1G, Supp Fig 1F), a classical marker of senescing cells (15). Finally, ^Prim^SCs displayed a significant increase in the percentage of cells positive for senescence-associated β-galactosidase (SA-β-gal) activity from T1 to T2, while ^Imm^SCs stayed below 2% and were largely unchanged (Figs. 1H, I, Supp Figs. 1G, H).

These data demonstrate that while primary cells rapidly acquire markers of senescence, immortalised SCs remain unchanged and continue to proliferate.

### Transcriptomic signatures of ageing are suppressed in ImmSCs

We next characterised differences in the onset of senescence between ^Imm^SCs and ^Prim^SCs, by performing a global transcriptomics analysis at T1 and T2. To focus on generalisable transcriptomic changes resulting from our immortalisation technique, we analysed two cell lines together in order to factor out effects particular to any one genotype. Indeed, principal component analysis revealed the two major drivers of variation in our dataset were ageing of the primary cells (PC1 - 23.2% variation) followed by genetic variation between the donor animals (PC2 - 6.9% of variation) (Fig 2A). As expected, aged ^Prim^SCs at T2 clustered away from ^Prim^SCs at T1. In contrast, there was no such shift in aged ^Imm^SCs between T1 and T2, and they remained clustered together. Comparing immortalised cells with the primaries at T1 revealed that they remained largely unchanged, with only 16 differentially expressed genes (DEGs) (Fig 2B, Supp Fig 2A).

**Figure 2:**
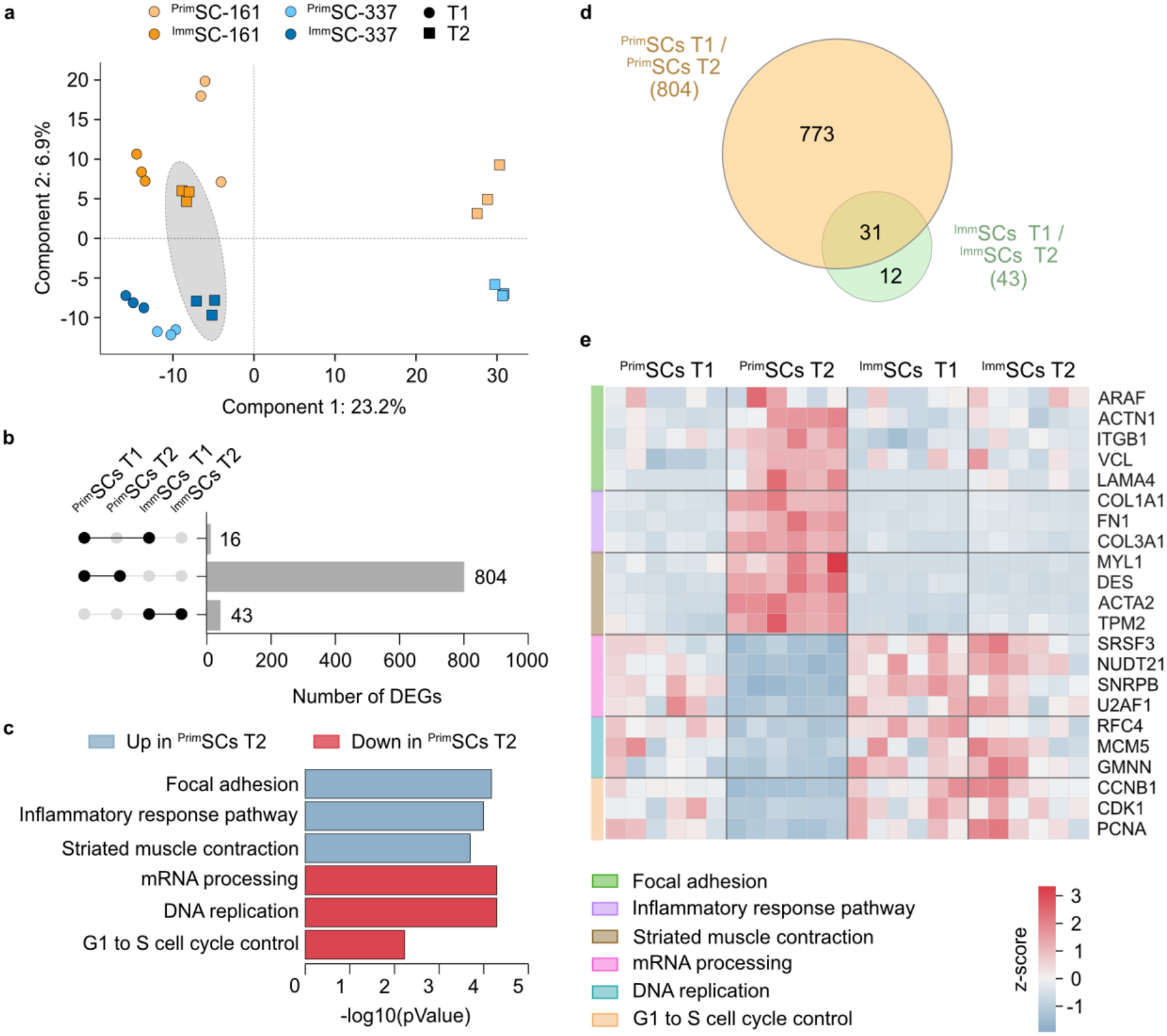
^Imm^SCs are transcriptionally similar to young ^Prim^SCs. (a) Principal component analysis (PCA) plot. ^Imm^SCs at T2 are highlighted inside an ellipse. (b) Number of Differentially Expressed Genes (DEGs) between relevant conditions. (c) Top three most significantly enriched pathways for ^Prim^SCs at T2. (d) Overlapping DEGs between ^Prim^SCs and ^Imm^SCs during ageing. (e) Heatmap displaying z-scores of gene expression in each pathway shown in panel c, for all conditions. Each column represents one replicate, each row represents a single gene.

Focusing on the effects of ageing in primary cells, we found 804 shared DEGs between both primary cell strains (Fig 2B). As these genes showed common regulation across two genetic backgrounds, we considered them to be general markers of ageing in bovine satellite cells. Performing gene set enrichment analysis, we found the top categories of genes downregulated as ^Prim^SCs age were broadly related to cell division (Fig 2C). Top categories of upregulated genes were focal adhesion, inflammatory response pathway, and surprisingly, striated muscle contraction (Fig 2C).

In contrast, we observed only 43 DEGs between T1 and T2 in immortalised cells (Fig 2B). Comparing ageing-related DEGs in ^Prim^SCs (i.e. 804 genes) and ^Imm^SCs (i.e. 43 genes), we discovered that 31/43 ^Imm^SC ageing-related genes were shared between the two (Fig 2D, Supp Fig 2B). Gene set enrichment analysis of these 31 genes failed to converge, suggesting that these shared ageing-related DEGs are non-systematic and not connected to any specific pathway. Additionally, we found only 2/43 DEGs overlapped with an orthogonal database for ageing-related transcriptional changes (16) (Supp Fig 2C). Conversely, most of the 804 markers of bovine satellite cell ageing remained unchanged in ^Imm^SCs, including those related to muscle functionality (Fig 2E).

Finally, to study whether immortalisation results in changes to myogenic potential, we examined genes related to muscle differentiation. ^Prim^SCs at T2 showed increased expression of several genes including MYL2, DES, and ACTA2 (Fig 2E), concomitant with the cell cycle exit described in Fig 1. This increase in muscle-specific gene expression in the absence of myogenic induction suggests that primary cells engage in a ‘spontaneous’ differentiation program, induced by cell-cell contact or as a response to ageing-related cell cycle exit. Consistent with this interpretation, we found that ^Imm^SCs stably maintain a low level of expression of these genes (Fig 2E).

Together, these data reveal that ^Imm^SCs retain a transcriptomic phenotype broadly characteristic of young primary satellite cells.

### Immortalisation of bovine SCs uncouples proliferation from loss of myogenic potential

As cell cycle exit is a key driver of bovine SC differentiation (2), we next investigated whether ^Imm^SCs showed defects in terminal myogenic differentiation. We performed 2D myogenic differentiation using two distinct serum-free differentiation media (Fig 3A, Table S1). While all three cell lines were different in the extent of coverage and thickness of differentiated myotubes, each ^Imm^SC qualitatively resembled its parental ^Prim^SCs (Fig 3B) at T1. The maximal extent of differentiation, quantified as the mean desmin-positive area per well (Methods), was also equivalent between the ^Imm^SCs and their matched ^Prim^SCs (Fig 3C), demonstrating no evidence of impaired myogenesis at T1.

**Figure 3:**
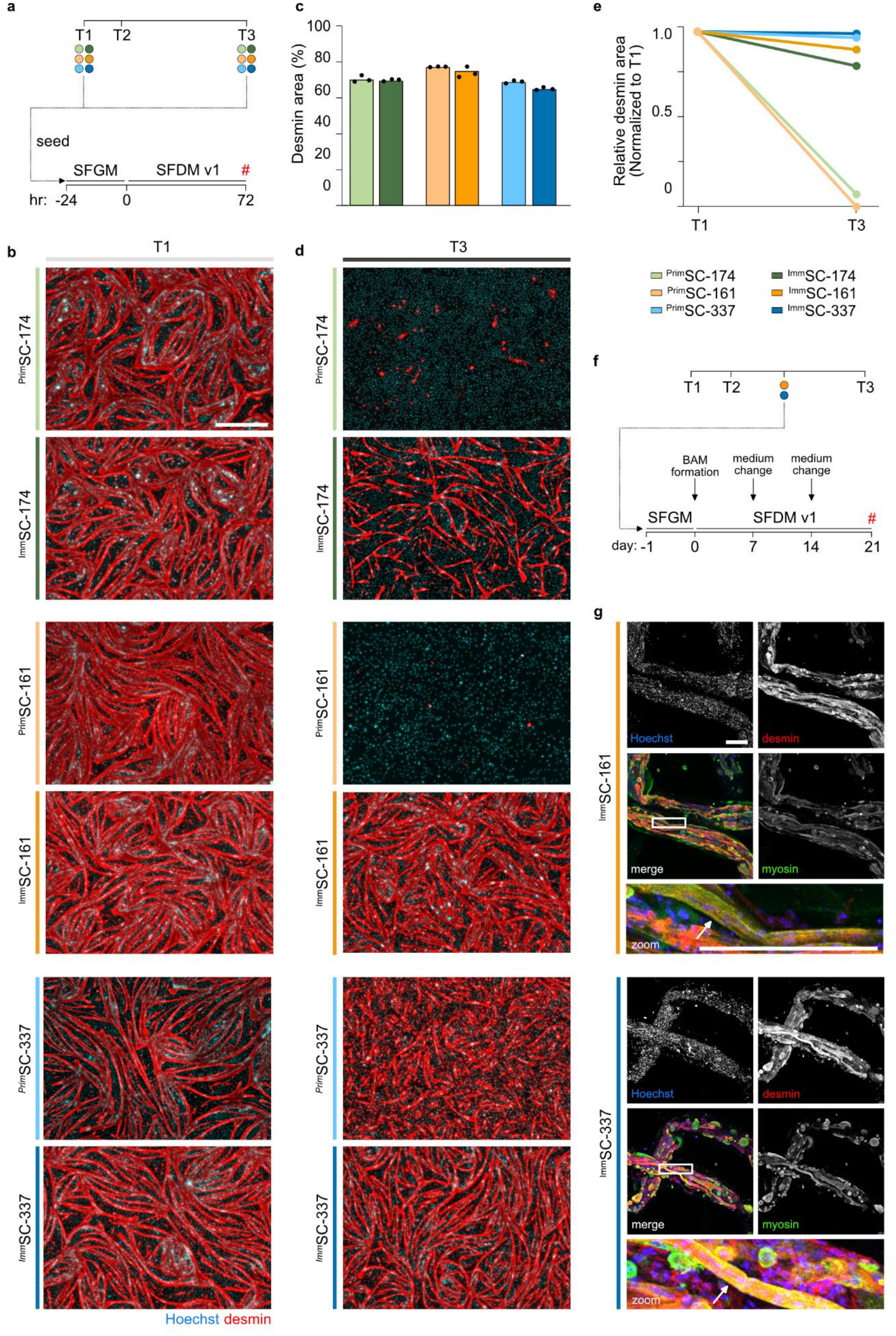
CDKN2A knockout partially rescues the age-induced decline in myogenic differentiation. (a) Schematic of myogenic differentiation protocol. Cells at T1 and T3 were cultured in serum-free growth medium (SFGM) for 24h followed by a switch to serum-free differentiation media (SFDMv1). After 72h in SFDMv1 cells were fixed, stained and imaged (red hashtag). (b) 2D myogenic differentiation at T1 after 72h in SFDMv1. Immunostaining for desmin (red), counterstained with Hoechst (cyan) to visualize nuclei. Scale bar, 500 µm. (c) Quantification of desmin area coverage from images in panel b. n*=*3 wells quantified per condition. (d) 2D myogenic differentiation at T3 after 72h in SFDMv1. Immunostaining for desmin (red), counterstained with Hoechst (cyan) to visualize nuclei. (e) Fold-change reduction in mean desmin area at T3 (Panel d) compared to T1 (Panel b) for all ^Prim^SCs and ^Imm^SCs. n=3 wells quantified per condition. (f) Schematic representation of 3D differentiation protocol used for ^Imm^SCs. Cells are cultured in SFGM for 24h before seeding in SFDMv1 in a bioartificial muscle (BAM) model system. SFDMv1 is replenished every 7 days. After 21 days BAMs are harvested for protein quantification and confocal microscopy (red hashtag). (g) Representative maximum-intensity projection fluorescence images after 21 days of 3D culture in a BAM. White arrows in zoom panels indicate overlap (yellow) between myosin heavy chain 1 (green) and desmin (red) staining. Nuclei are counterstained with Hoechst (blue). Scale bars, 200 µm.

To mimic cellular ageing encountered during the scale-up of a cultivated meat bioprocess, we investigated myogenic potential after extended culture (T3, day 57 of culture, Fig 3D). Qualitative differences between primary cells from the three genetic backgrounds were apparent: while ^Prim^SC-337 partially retained the ability to differentiate after long-term culture, both ^Prim^SC-161 and ^Prim^SC-174 completely lost myogenic potential (Figs 3B, D). In contrast, the matched ^Imm^SC counterparts all maintained an improved differentiation potential. However, the extent of rescue varied by genetic background. ^Imm^SC-337 and ^Imm^SC-161 both showed qualitative and quantitative maintenance of the ‘young’ differentiation phenotype. ^Imm^SC-174 declined in differentiation capacity over time, albeit less than its primary counterpart (Fig 3E). We observed a similar pattern of sustained differentiation in ^Imm^SCs compared to the progressive decline in ^Prim^SCs when differentiation was induced with SFDMv2, a medium specifically designed for stronger myogenic induction (2) (Supp Fig 3, Supp Table 1). As expected, while maximum desmin well coverage was higher with SFDMv2, the trends were consistent with SFDMv1 and ^Imm^SC-174 continued to show only a partial rescue of age-induced decline in myogenic potential (Supp Fig 3).

We next investigated whether ^Imm^SC-161 and ^Imm^SC-337 were also able to differentiate in a bioprocess-relevant bio-artificial muscle (BAM) model system (Methods). ^Imm^SCs were seeded in self-assembling alginate-based microfibres, before being induced with SFDMv1 for 21 days (Fig 3F). Both ^Imm^SC lines successfully formed myotubes co-expressing classical markers myosin heavy chain I and desmin (Fig 3G, arrows).

Thus, despite sustaining their rate of cell cycle entry over 75 population doublings, ^Imm^SCs maintain their myogenic potential.

### ^Imm^SCs are stress-resistant and non-tumourigenic

As ^Imm^SCs are generated through disruption of a cell cycle regulator, we next examined their ability to respond to mitogenic and cell-contact stimuli in a short-term proliferation assay (Methods).

First we studied the dependency on hepatocyte growth factor (HGF), fibroblast growth factor 2 (FGF-2), and triiodothyronine (T_3_) – 3 factors essential for satellite cell proliferation (17), and significant cost-drivers for the scale-up of cultivated meat. Leaving out two of the three factors along with a reduction to 0.1x in the remaining factor, resulted in a significant decrease in proliferation rate for immortalised and primary cells (Fig 4A). Keeping all factors in, but reducing their concentration by 10-fold, resulted in a significant reduction in proliferation for the primary cells. However, the proliferation rate of the matched immortalised cell line remained unchanged, demonstrating a reduced dependence on exogenous mitogenic signals (Fig 4A).

**Figure 4:**
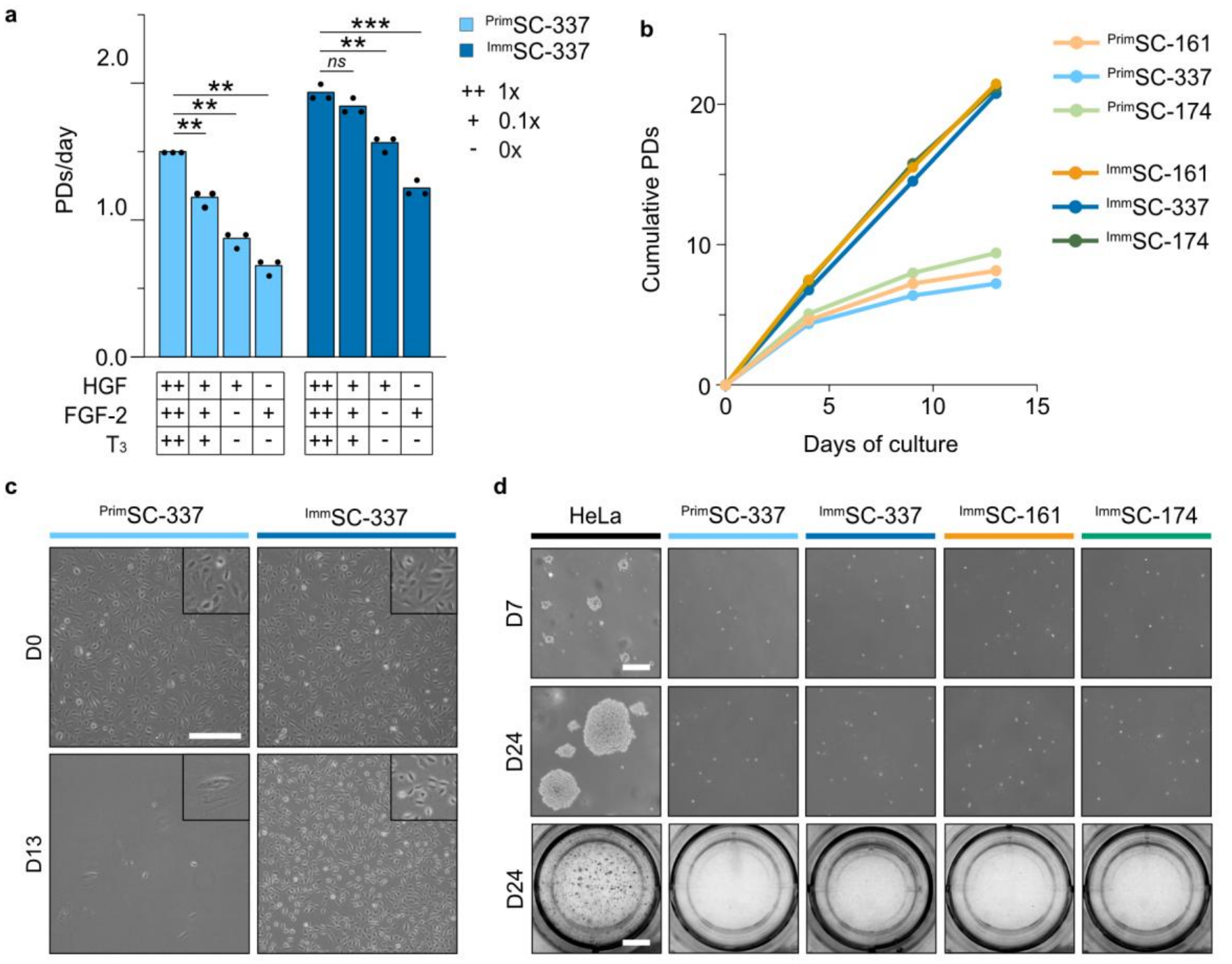
^Imm^SCs have a reduced dependence on proliferative stimuli and remain non-transformed. (a) Relative growth rates of ^Prim^SC-337 and ^Imm^SC-337 in different growth-factor medium formulations. Cells were cultured for four days in SFGM with various growth factor combinations and concentrations (including full-factor control, 0.1x GFs, and specific 0.1x reductions of HGF and FGF-2, as indicated by plus signs) (*n*=3). (b) Growth curve of ^Prim^SCs and ^Imm^SCs cultures during low seeding density (0.5 x 10^3^ cells/cm^2^) passaging. Points on curves indicate a new passage, PDs = population doublings. (c) Representative phase contrast images of ^Prim^SC-337 and ^Imm^SC-337 cultures at two timepoints shown in B. Scale bar, 500 µm. (d) Soft agar colony formation assay of ^Prim^SCs and ^Imm^SCs at Day 7 and Day 24 of culture. HeLa cells serve as positive control. Scale bars, 200 μm (top and middle rows) 5 mm (bottom row).

Next, we looked at the ability of ^Imm^SCs to proliferate under reduced cell-cell contact cues. In 2D tissue culture, or in scale-up systems such as on microcarriers (18), a seeding density of 5 x 10^3^ cells/cm^2^ optimally balances cell number needed to seed the vessel against expansion potential. Lowering the seeding density would allow for a greater number of bioreactors to be seeded from the same cell bank. To investigate the ability of ^Imm^SCs to thrive under extreme low-confluency conditions, we cultured them at a 10-fold lower density at 0.5 x 10^3^ cells/cm^2^ for 3 continuous passages. Under these conditions, ^Imm^SCs were able to sustain their doubling times of 14.53 ± 0.01h (Supp Fig 4A), achieving up to 21.14 ± 0.34 PDs in 13 days (Fig 4B). In contrast, primary cells proved highly sensitive to low-density conditions within one passage and were unable to subsequently recover (Fig 4B). Furthermore, primary cultures displayed a stressed morphology, characterised by enlarged and elongated cells, whereas immortalised retained their compact appearance (Fig. 4C, Supp Fig 4B).

As immortalised cell lines possess a reduced dependency on exogenous mitogens and have the ability to grow at low densities, we next asked whether they had acquired malignant characteristics beyond an extended replicative lifespan. To this end, we assessed anchorage-independent growth capacity using a soft agar colony formation assay (Methods). HeLa cells, used as a positive control for transformation, formed robust colonies (Fig. 4D) confirming the validity of the assay. However, even after 24 days of culture, all three ^Imm^SC lines failed to form observable colonies (either macroscopically or microscopically) exhibiting a colony-formation phenotype indistinguishable from primary cells (Fig 4D).

Together, these results demonstrate that ^Imm^SCs have an expanded mitogenic capacity while maintaining a non-tumourigenic phenotype.

## Discussion

Commercial scalability and early-stage research in cultivated meat are fundamentally constrained by the finite replicative lifespan of primary cells.

While immortalisation strategies have been recently described for bovine fibroblasts (14) and satellite cells (7), they are either lengthy and uncontrolled, or incompatible with food safety regulatory frameworks. To address this bottleneck, we developed a reproducible method for generating immortalised bSCs via simultaneous targeted disruption of p14ARF and p16INK4a. This shared genetic locus is central to cell cycle arrest and combinations of mutations in both genes have been correlated with dysregulated growth in diverse mammalian cell types (19–23). By applying this strategy to primary cells isolated from three genetically distinct bovine breeds, we demonstrated that our single-locus knockout effectively reduces inter-animal phenotypic variability in both proliferation rate and replicative capacity. Bovine ^Imm^SCs therefore acquire more predictable proliferation rates as well as greatly extended population doubling runways, making them suitable for prolonged culture *in vitro*, a crucial step in cultivated meat production.

Our findings indicate that the rapid senescence of primary bSCs is driven by the hyperactivation of cell cycle inhibitors at the CDKN2A locus, rather than telomere shortening alone. By disrupting this locus, gene-edited ^Imm^SCs successfully bypass the senescent state and retain characteristics of "younger" satellite cells. This is a key advantage over methods that rely on telomerase overexpression, which may not address the primary drivers of senescence in these cells. Additionally, the CDKN2A knockout strategy lowers the signalling threshold for cell cycle progression, rendering cells less dependent on external growth factors and culture conditions. This shift from an externally-driven to an internally-driven state results in highly predictable growth kinetics. Despite these changes, ^Imm^SCs remain untransformed and demonstrate the ability to exit cell cycle through contact inhibition, myogenic differentiation, or by soft-agar assay (24).

Our use of an mRNA-based “hit-and-run” editing system addresses the primary safety and regulatory concerns associated with viral or plasmid-mediated immortalisation. Synthetic mRNA allows for transient nuclease expression before being degraded by endogenous pathways (25), resulting in no remaining footprint of the gene editing tools. This circumvents genomic integration and therefore eliminates the risk of insertional mutagenesis or the persistence of transgenic DNA sequences. Additionally, the double-nickase approach requires two independent guide RNA targeting events, effectively increasing the targeting sequence length while suppressing off-target double stranded nuclease cuts. Previous studies have demonstrated a reduction of 50-1500-fold in non-specific gene editing activity (26), thus addressing potential issues related to the specificity of wild-type *Sp*Cas9.

Together, this aligns our immortalisation strategy with ‘product-based’ regulatory frameworks described for use of gene editing in agriculture (27). Finally, our method requires only a few weeks to complete, compared to spontaneous immortalisation which can take many months, and is fundamentally unpredictable (14).

In conclusion, the development of gene-edited, immortalised bovine satellite cells that retain differentiation capacity represents a significant step towards a scalable and consistent source material for cultivated meat. By overcoming limitations of primary cell lines, this work provides a robust platform that could accelerate both research and commercialisation efforts throughout the industry. Ultimately, the principles of this immortalisation strategy may be broadly applicable to other species, paving the way for a new generation of cell lines for cellular agriculture.

## Methods

### Cell isolation and purification

Muscle-derived stem cells were isolated from bovine semimembranosus muscle immediately post-slaughter, following previously established protocols (3,17). Briefly, muscle fibres from freshly harvested bovine muscle were digested with collagenase (CLSAFA, Worthington) for 1h at 37 °C. The digest was sequentially filtered through 100 μm and 40 μm cell strainers. Red blood cells were eliminated using Ammonium-Chloride-Potassium (ACK) lysis buffer (1 min, room temperature). Cells were plated in serum-free growth medium (SFGM, Supplementary Table 1) on fibronectin-coated (4 μg/cm^2^ bovine fibronectin, F1141, Sigma-Aldrich) tissue cultureware. Satellite cells (SCs) were purified via fluorescence-activated cell sorting (FACS) as previously described (17). Cells were stained with ITGA7-APC and ITGA5-PE (Supplementary Table 2) and ITGA7 positive cells were sorted using a MACSQuant Tyto Cell Sorter (Miltenyi Biotec).

### Cell culture

SCs were proliferated in a defined serum-free growth medium (SFGM; Supplementary Table 1) on laminin 521 (0.5 μg/cm^2^, LN521-05, Biolamina) coated tissue culture vessels, at 37 °C in 5% CO_2_. At passaging, flasks were washed with PBS and incubated with Trypsin-EDTA (0.05%) for 5 minutes at 37 °C in 5% CO_2_. Trypsin was inactivated with Soybean Trypsin Inhibitor 0.05% (Sigma-Aldrich).

### Generation of CDKN2A knockout SCs

^Imm^SCs were generated via electroporation with the Nucleofector™ 2b (Lonza). 2 x 10^6^ primary bovine satellite cells were resuspended in 100 μl Cell Line V kit buffer and mixed with 2.5ug CleanCap® Cas9 nickase (Cas9-D10A) mRNA (Trilink Technologies) and 2.5 μM of each custom single guide RNA (sgRNAs) (Genscript). The two sgRNAs were designed to target exon 2 of bovine CDKN2A (ARS-UCD2.0, chr8:22,118,308- 22,118,614) in a PAM-out orientation with an offset of 31 base pairs (Supplementary Table 3). Following electroporation with program B032, cells were gently mixed with 400 μl PSA-free SFGM and seeded onto a laminin-coated T175 flask. The day following electroporation, the medium was exchanged for antibiotic-containing SFGM. Cells were harvested three days post-electroporation and 5 x 10^5^ cells per line were pelleted and frozen at -70 °C for later validation of the genetic edit. The remaining harvested cells were cryopreserved in Nutrifreeze (Sartorius).

### Genetic edit confirmation in ^Imm^SCs

Genomic DNA (gDNA) was isolated from pellets of 5 x 10^5^ cells taken 3 days post-electroporation using the DNeasy Blood & Tissue Kit (Qiagen) and quantified using Nanodrop™ (ThermoScientific). The target region in the CDKN2A locus was amplified via PCR using Phusion polymerase (New England Biolabs) with primers designed over 250 bps from the annealing site of each sgRNA (Supplemental Table 3). Phusion GC buffer and 2.4% DMSO were used for the reaction. Thermal cycling consisted of an initial denaturation step of 30 seconds at 98 °C, followed by 35 cycles of 98 °C for 10s, 69 °C for 30s and 72 °C for 45s, and a final extension step of 10 minutes at 72 °C. The resulting 707 bp band was purified using Wizard® SV Gel and PCR Clean-Up System (Promega) and sent for Sanger sequencing (Macrogen). Knockout efficiency (measured as percentage of indels) was estimated using CRISPR Edits (ICE) tool (Synthego Corporation, https://ice.synthego.com/#/) (13).

### Long-term proliferation assay

For long-term proliferation assays (Fig. 1), ^Prim^SCs and ^Imm^SCs were cultured as described above over the course of indicated days or passages. At the end of each passage, each condition was harvested, counted (Countess 3, Thermo Fisher) and reseeded (at 2 or 4 x 10^3^ cells/cm^2^ for a 3-day or 4-day passage, respectively). Myogenic differentiation assays, immunofluorescence stainings, or flow cytometry assays were performed at different timepoints as indicated in the text. Timepoints 1, 2 and 3 correspond to 3, 17 and 57 days of culture, respectively (Fig 1C).

### Cell cycle analysis

Cells were harvested and prepared as a single-cell suspension to a final concentration of 2.5 x 10^5^ cells/mL in flow buffer (1% Bovine Serum Albumin in PBS). Cells were fixed with 4% PFA and permeabilised with 0.1% saponin in flow buffer. Fixed cells were stained for 15 min at 4 °C with Ki67-PE (Miltenyi Biotec) or isotype-PE (Miltenyi Biotec). Cells were analysed by flow cytometry using a MACSQuant 10 (Miltenyi Biotec). Analysis was performed using FlowLogic software. Gating was set for each condition based on its isotype control (<1.5% of positive events). Ki-67 gating for T2 ^Prim^SCs was adjusted relative to their specific matched isotype control (<1.5% of positive events) to account for the observed increase in baseline fluorescence.

### Senescence assay

Senescence-associated b-galactosidase (SA-β-gal) activity was detected by measuring the conversion of X-gal into a blue precipitate using the Senescence Detection Kit (QIA117, Sigma-Aldrich) according to the manufacturer’s instructions. In short, cells were fixed in a 12-well plate for 15 minutes with Fixative Solution, washed with PBS and incubated in the Staining Solution Mix at 37°C overnight. The next day the solution was removed and nuclei were counterstained with DAPI. The number of cells quantified (‘n’) ranged from 215-969 for the ^Prim^SC conditions, and between 565-753 for the ^Imm^SC conditions. Colour (brightfield) and fluorescence (monochrome, DAPI channel 357/447 nm) images were captured with an EVOS™ M5000 (Invitrogen) (10x/0.3N.A.) for each field of view. Imaging settings were held constant between conditions. To quantify cytoplasmic precipitate, the DAPI channel was used to generate a nuclear mask, and the mask was then dilated and converted into a cytoplasmic ring mask via custom scripts in ImageJ (NIH) (available from authors upon request). These masks were applied to the RGB brightfield image, and the R channel was used to quantify the average X-gal intensity within the cytoplasmic ring. We empirically determined a threshold of 50 to classify a cell as positive.

### Immunofluorescent staining (nuclei size)

Cells were seeded onto laminin-coated 8-well chamber slides (Ibidi) at the relevant timepoints. Following fixation with 4% PFA, cells were permeabilised with 0.2% Triton X-100 and blocked in 2% bovine serum albumin (BSA). Lastly, cells were stained with DAPI (0.5 ug/mL) for 10 minutes, washed with PBS and mounted in Fluoromount-G (Invitrogen). Images were acquired with 10x/0.4 N.A. objective (TCS SP8, Leica Microsystems) in the DAPI channel (357/447 nm). The number of cells quantified (‘n’) ranged from 180-719 for the ^Prim^SC conditions, and between 184-658 for the ^Imm^SC conditions. To quantify nuclear size, DAPI images were segmented and mask areas were quantified using a custom nuclei-detection script in ImageJ (NIH) (available upon request).

### Myogenic differentiation assay

Cells were differentiated on 0.5% Matrigel-coated cell culture vessels at a seeding density of 3.5 × 10^4^ cells/cm^2^. SCs were seeded in SFGM for 24 h, after which medium was exchanged to SFDMv1 or SFDMv2 to induce myogenic differentiation (Supplementary Table 1). Cells were fixed at peak differentiation, 72h for SFDMv1 and 48h for SFDMv2.

### Immunofluorescent staining (myogenic differentiation)

Cells were fixed with 4% paraformaldehyde (PFA), permeabilised with 0.5% Triton X-100 and blocked in 5% bovine serum albumin (BSA). Fixed cells were stained with rabbit α-desmin and respective secondary antibody (Supplementary Table 2) and Hoechst 33342 (Thermo Fisher Scientific). Cells were imaged using a high content imager (ImageXpress Pico Automated Cell Imaging System, Molecular Devices). DAPI channel images were segmented using a custom nuclei-detection script (ImageJ, NIH). For the desmin channel, uneven illumination was first corrected by performing a local contrast adjustment followed by an auto local threshold using the Phansalkar algorithm (ImageJ, NIH). The resultant thresholded binary image was quantified to determine the desmin-positive area. The reported desmin-area corresponds to the proportion of total area that is desmin-stained in the acquired image.

### RNA sequencing

Three pellets of 1 x 10^6^ cells were collected from ^Prim^SCs and ^Imm^SCs of strains 161 and 337 at T1 and T2. Pellets were immediately resuspended in lysis buffer (Invitrogen) and stored at -70 °C. mRNA extraction, cDNA preparation and sequencing libraries preparation was performed as described in Mitić et al. (28), using a newer version of the PCR-cDNA Barcoding kit (SQK-PCB114.24). Libraries were sequenced using two R10x/FLO-MIN114 flow cells (Oxford Nanopore Technologies) on a MinION (Oxford Nanopore Technologies). Basecalling was done using Dorado version 0.8.2 (Oxford Nanopore Technologies, https://github.com/nanoporetech/dorado) with the high-accurate setting and a minimal q-score threshold of 10 with subsequent de-multiplexing and barcode removal. Using Minimap2 version 2.26-r1175 (29) with the preset settings for Oxford nanopore reads (-ax map-ont), filtered reads were aligned to the bovine transcriptome (ARS-UCD2.0), and quantification was performed using Salmon version 1.10.2 (30). Quantified data from Salmon was imported with tximport (31). Differential gene expression analysis was conducted using the DESeq2 package (32). Gene set enrichment analysis was performed for Wikipathways [data released 10 Mar 2026] (33) using the Piano R package (34). Gene set scores were calculated using 7 methods: mean, sum, median, GSEA, PAGE, stouffer’s and tail strength. Each method was run with 1,000,000 permutations and a gene set size limit of minimum 10 and maximum 500. Median adjusted p-value across all seven enrichment methods was reported as the final p-value.

### Alginate BAM fabrication and immunofluorescent staining

Alginate BAMs were fabricated as described previously in (5). Briefly, SCs were mixed with RGD-modified alginate and SFDM v1 (1:1 volume ratio) to obtain a final concentration of 5 x 10^7^ cells/mL. Gel mixtures were extruded into 100 mM CaCl_2_ solution for 5 min for crosslinking. Subsequently, BAMs were washed and incubated in SFDM v1 for 21 days. Media was replenished every 7 days. BAMs were harvested for protein quantification and confocal microscopy after 21 days. For confocal, samples were fixed in 4% PFA, permeabilised in 0.2% Triton X-100 and stained as described above for 2D samples, using the indicated antibodies or reagents (Supplementary Table 2). Imaging was performed using a confocal microscope (TCS SP8, Leica Microsystems) with 10x/0.4 N.A. objective and 6 μm Z-steps. Presented images are maximum intensity projections.

### Reduced growth factor supplementation

To evaluate the effects of growth factor restriction on ^Prim^SCs and ^Imm^SCs, cells were seeded at 2 x 10^3^ cells/cm^2^ in laminin-coated T25 flasks (n=3). Cells were cultured for one passage in four distinct media formulations: complete SFGM (Supplementary Table 1), SFGM with 0.1x FGF-2, 0.1x HGF and 0.1x T_3_, SFGM with 0.1x HGF and SFGM with 0.1x FGF-2.

### Soft agar colony formation assay

Stock solutions of 1.2% and 0.8% UltraPure Low Melting Point Agarose (Thermofisher) were prepared in distilled water and autoclaved. To prepare the base layer, 1.2% agarose was melted and cooled to 42 °C in a water bath. Simultaneously, 2x culture medium, DMEM (Gibco) supplemented with 20% FBS (Gibco) and 2% PSA (PAN Biotech), was equilibrated to 37 °C. The cooled agar was diluted 1:1 (v/v) with the warmed medium to achieve a final concentration of 0.6% agar. 500 ul was dispensed into each well of a 12-well plate and incubated at 4 °C for 1h to solidify. For the upper layer, 0.8% agarose was melted and cooled to 42 °C. Cells were harvested via trypsinisation, counted, and resuspended in pre-warmed 2x culture medium. The cell suspension was mixed 1:1 with the cooled agarose to achieve a final density of 1.25 x 10^5^ cells per well in a total volume of 500 ul. The mixture was dispensed onto the base layer and incubated at 4 °C for 15 min to allow solidification. Subsequently, 250 ul of 1x culture medium, (DMEM (Gibco) supplemented with 10% FBS (Gibco) and 1% PSA (PAN Biotech), was gently added on top of the agarose. Cultures were incubated at 37 °C, with fresh medium replenished as necessary. Colony formation was imaged on days 7 and 24.

## Statistical analyses

Statistical significance was assessed using Prism v.9.4.1 (GraphPad). Analysis between two groups was performed using a t-test. Paired t-tests were used for samples in Figure 1, while unpaired Welch’s t-tests were applied for independent group comparisons in Figure 4. Adjusted p-values used throughout the figures were: *P ≤ 0.05; **P ≤ 0.01; ***P ≤ 0.001; ****P ≤ 0.0001.

## Author contributions

S.S., L.S., B.M., A.B., S.S., I.G., R.H., R.D, L.M. and C.B. performed experiments and analysis. S.S., L.S., J.P., J.F. and D.R. wrote the manuscript with input from all authors. D.R. supervised the study.

## Data availability statement

All data and custom scripts are available upon request. RNAseq data has been uploaded to GEO (GSE352698).

## Ethics statement

Bovine skeletal muscle tissue was obtained from a registered commercial slaughterhouse post-mortem. No live animals were subjected to experimental procedures.

