## Supplementary Data for "Transgene-free immortalisation of bovine satellite cells by genetic disruption of CDKN2A"

**a**

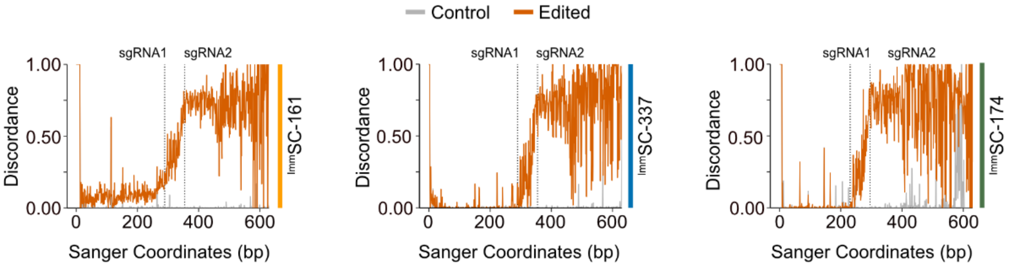


**b**

| | Indel % |
| --- | --- |
| $^{Imm}$SC-161 | 94 |
| $^{Imm}$SC-337 | 95 |
| $^{Imm}$SC-174 | 96 |

**c**

| | $DT_{avg}$ (T1-T3) | $DT_{avg}$ (T1-T2) | $DT_{avg}$ (T2-T3) | $DT_{avg}$ ($T_{D27}$ - $T_{D57}$) |
| --- | --- | --- | --- | --- |
| $^{Prim}$SCs | 66.8 ± 35.0 h | 41.3 ± 10.9 h | 82.2 ± 48.9 h | 62.2 ± 61.0 h |
| $^{Imm}$SCs | 17.4 ± 0.3 h | 16.9 ± 0.6 h | 17.7 ± 0.6 h | 18.1 ± 0.8 h |
| $^{Prim}$SC-174/337 | 53.2 ± 36.4 h | 41.6 ± 15.4 h | 49.0 ± 26.9 h | 27.0 ± 1.5 h |

**d**

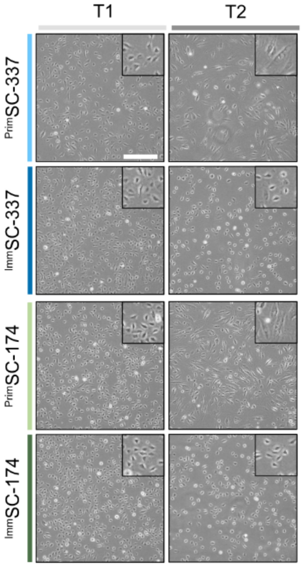


**e**

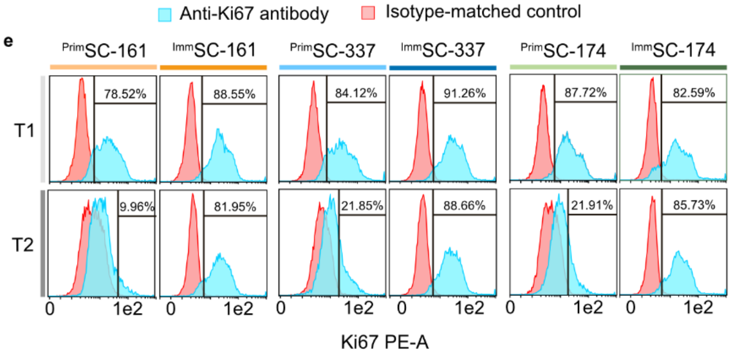


**f**

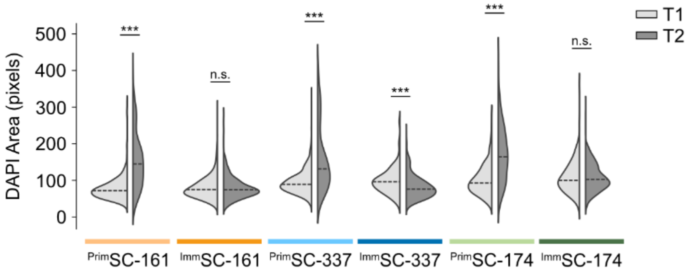


**g**

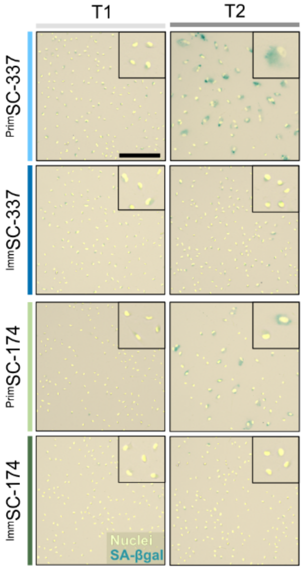


**h**

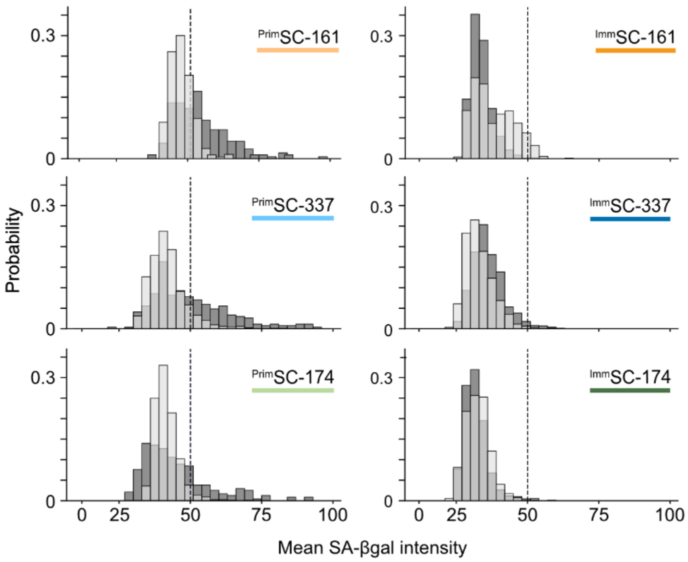

**Supplementary Figure 1:**

(a) Discordance plots for each $^{Prim}$SC (control, in grey) and $^{Imm}$SC (edited, in orange) pair, based on Sanger sequencing data of the target region. The location of sgRNAs is marked by dashed vertical grey lines. Peaks indicate discordance from the reference sequence.

(b) Indel percentage at the target locus following gene editing. Calculated with *EditCo (ice.editco.bio)* based on Sanger sequencing data.

(c) Average doubling times ($DT_{avg}$) of $^{Prim}$SCs and $^{Imm}$SCs at relevant intervals. $T_{D27}$-$T_{D57}$ represents the interval at which $^{Prim}$SC-174 and $^{Prim}$SC-337 regained their proliferative behaviour.

(d) Phase contrast images of matched $^{Prim}$SCs and $^{Imm}$SCs at T1 and T2. Scale bar, 500 µm.

(e) Ki-67 gating used to calculate mean Ki-67 positivity in **Fig 1F**. Anti-Ki-67 staining in blue, isotype-matched control is shown in red. Gating is set at <1.5% events for each isotype control.

(f) Nuclear area distributions of $^{Prim}$SCs and $^{Imm}$SCs at T1 and T2, quantified via DAPI staining. Mean of each distribution is indicated with a dashed line.

(g) Representative brightfield images of SA-β-gal staining of matched $^{Prim}$SCs and $^{Imm}$SCs at T1 and T2. The presence of blue precipitate identifies senescent cells. Nuclear masks pseudocoloured yellow for visibility. Scale bar, 300 µm

(h) Mean nuclear SA-β-gal intensity of $^{Prim}$SCs and $^{Imm}$SCs at T1 and T2. n>200 for each condition. Distributions are normalised to 1, bin widths were fixed at an interval of 3. Threshold for SA-β-gal positivity is shown as a dotted vertical line at 50.

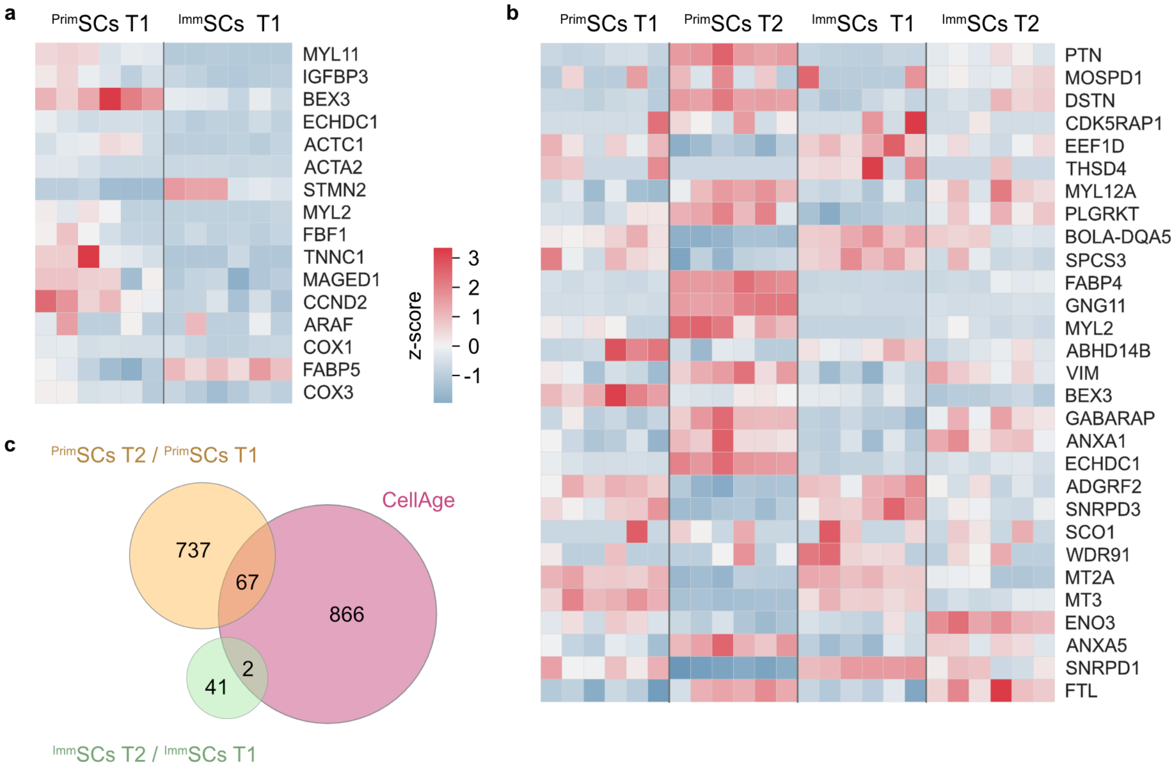


**Supplementary Figure 2:**

(a) Heatmap displaying z-scores of gene expression for the 16 overlapping DEGs between $^{Prim}$SCs and $^{Imm}$SCs at T1. Each column represents one replicate, each row represents a single gene.

(b) Heatmap displaying z-scores of gene expression of the overlapping DEGs between $^{Prim}$SCs and $^{Imm}$SCs during ageing, for all conditions. Each column represents one replicate, each row represents a single gene.

(c) Overlap between the cell senescence genes listed in the CellAge Database and the DEGs found during ageing of $^{Prim}$SCs and $^{Imm}$SCs. Chi-squared test for overlap between DEGs in $^{Prim}$SCs, $^{Imm}$SCs and CellAge genes ($\chi^2 = 0.3293$, $p = 0.5660$).

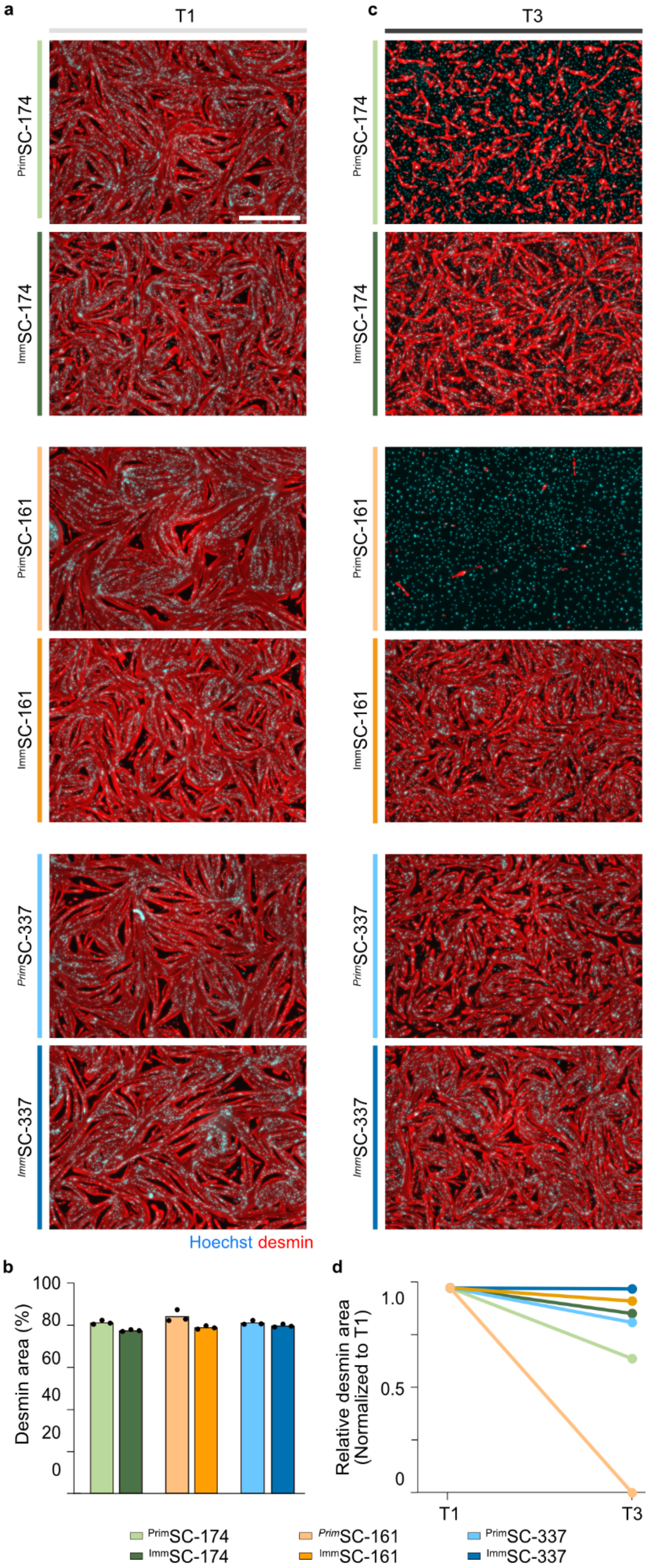


**Supplementary Figure 3:**

(a) 2D myogenic differentiation at T1 after 48h in SFDMv2. Immunostaining for desmin (red), counterstained with Hoechst (cyan) to visualize nuclei. Scale bar, 500 µm.

(b) Quantification of desmin area coverage from images in panel A. n=3 wells quantified per condition.

(c) 2D myogenic differentiation at T3 after 48h in SFDMv2. Immunostaining for desmin (red), counterstained with Hoechst (cyan) to visualize nuclei.

(d) Fold-change reduction in mean desmin-positive area at T3 (Panel C) compared to T1 (Panel A) for all $^{Prim}$SCs and $^{Imm}$SCs. n=3 wells quantified per condition.

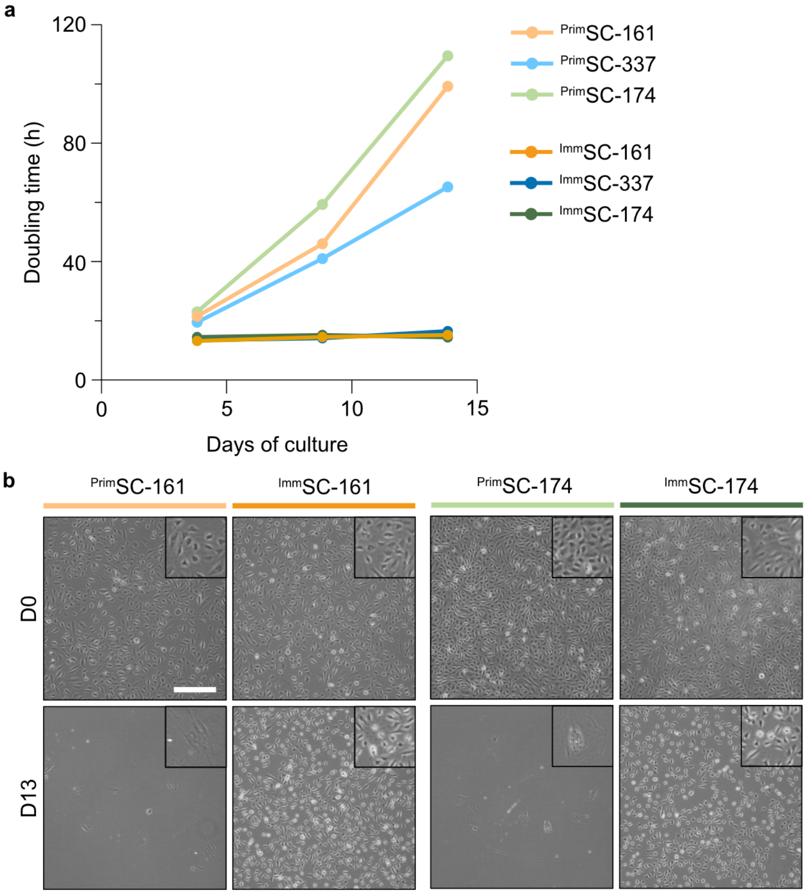


**Supplementary Figure 4:**

(a) Doubling times (hours) of $^{Prim}$SCs and $^{Imm}$SCs cultures during low seeding density (0.5 x $10^3$ cells/$cm^2$) passaging. Points on curves indicate a new passage.

(b) Representative phase contrast images of $^{Prim}$SCs and $^{Imm}$SCs cultures at two timepoints shown in Fig 4B. Scale bar, 500 µm.

### Supplementary information

#### Supplementary Table 1. Serum-free medium formulations

| Component | Supplier | Concentration |
| --- | --- | --- |
| **Serum free growth medium (SFGM)** | | |
| DMEM/F-12 | 074-91389BX, Gibco | |
| α-linolenic acid | L2376, Sigma Aldrich | 1.0 µg $ml^{-1}$ |
| bFGF-2 | 100-18B, Peprotech | 10 ng $ml^{-1}$ |
| Bovine Serum Albumin (BSA) | A9418, Sigma Aldrich | 5.0 mg $ml^{-1}$ |
| bHGF | 100-39H, Peprotech | 50 ng $ml^{-1}$ |
| D-glucose | G7021, Sigma Aldrich | 17.7 mM |
| Ethanolamine | 398136, Sigma Aldrich | 2.0 mg $l^{-1}$ |
| Glutamax | 35050061, ThermoFisher | 2.0 mM |
| Hydrocortisone | H088, Merck | 0.1 µM |
| L-ascorbic acid 2-phosphate (Vitamin C) | A8960, Sigma Aldrich | 50 µg $ml^{-1}$ |
| Penicillin/Streptomycin/Amphotericin (PSA) | P06-07300, PAN Biotech | 1.0 % |
| Recombinant Human Insulin | 10-365, Biogems | 2.0 µM |
| Recombinant Human Transferrin | 10-366, Biogems | 0.1 µM |
| Selenium | S5261, Sigma Aldrich | 0.0067 µg $ml^{-1}$ |
| Triiodothyronine ($T_3$) | T6397, Sigma Aldrich | 20 ng $ml^{-1}$ |
| **Serum free differentiation medium (SFDM v1)** | | |
| DMEM | A14430-01, Gibco | |
| EGF-1 | AF-100-15, Peprotech | 10 ng $ml^{-1}$ |
| D-glucose | G7021, Sigma | 5.5 mM |
| GlutaMax | 35050061, ThermoFisher | 2 mM |
| Human Serum Albumin | Rc HA NW20, Richcore Lifesciences | 0.5 mg $ml^{-1}$ |

| | | |
|---|---|---|
| ITSE | 00-101, biogems | 2% |
| L-ascorbic acid 2-phosphate (Vitamin C) | A8960, Sigma Aldrich | 40 µM |
| Lysophosphatidic acid (LPA) | L7260, Sigma Aldrich | 1 µM |
| MEM Amino Acids Solution | 11130-051, ThermoFisher | 0.50% |
| $NaHCO_3$ | P2256, Sigma Aldrich | 6.5 mM |
| PSA | P06-07300, PAN Biotech | 1% |
| Soy hydrolysates | 58903C, Merck | 1% |
| Sodium l-lactate | 71718, Sigma | 10 mM |
| Sodium pyruvate | P2256, Sigma Aldrich | 0.5 mM |
| **Serum free differentiation medium (SFDM v2)** | | |
| SFDM v1 + | | |
| ATRA (trans-retinoic acid) | 554720, Millipore | 500 nM |
| DAPT, gamma-Secretase inhibitor | ab120622, Abcam | 5 µM |
| PD0325901 | S1036, Selleckchem | 1 µM |

Supplementary Table 2. Antibodies used in this study

| Target | Colour | Supplier | Reference | Dilution | Application |
| --- | --- | --- | --- | --- | --- |
| ITGA5 | PE | Miltenyi Biotec | 130-110-532 | 1:50 | Flow |
| ITGA7 | APC | Miltenyi Biotec | 130-123-833 | 1:50 | Flow |
| desmin | - | Abcam | ab80503 | 1:400 | IF |
| rabbit | DyLight550 | Thermo Fisher Scientific | SA5-10033 | 1:250 | IF |
| Ki67 | PE | Miltenyi Biotec | 130-120-417 | 1:50 | Flow |
| REA Control Antibody | PE | Miltenyi Biotec | 130-118-347 | 1:50 | Flow |
| myosin 1 (MYH1) | - | Merck | M1570 | 1:1000 | IF |
| desmin | - | Abcam | ab227651 | 1:400 | IF |
| rabbit | AF488 | Thermo Fisher Scientific | A-21206 | 1:500 | IF |
| mouse | AF633 | Thermo Fisher Scientific | A-21050 | 1:500 | IF |

##### Supplementary Table 3. RNA and DNA sequences

| | |
|---|---|
| Targeting sgRNA 1 | 5’-TGTCCTCTGCAGCCGCGCGC-3’ |
| Targeting sgRNA 2 | 5’-CGCGGAAGGTCCGGCAGGTG-3’ |
| Non-targeting sgRNA 1 | 5’-TACCAGCAGAACACCCCCAT-3’ |
| Non-targeting sgRNA 2 | 5’-TGCCGTCCTCGATGTTGTGG-3’ |
| Forward primer | 5’-ACTTGCGGATTGTCAGCGCA-3’ |
| Reverse primer | 5’-GGAGCCTCCGGAGTGTTCAGT-3’ |
